# An air-breathing sea slug regenerates vertebrate-like extracephalic camera eyes: a new model for comparative studies of eye regeneration

**DOI:** 10.64898/2026.12.29.777252

**Authors:** Shunya Kuroda, Ryutaro Goto, Sosuke Fujita, Satoru Okuda

## Abstract

The camera eye, defined by a lens that focuses light onto a retina lining a single chamber, has evolved independently in vertebrates, mollusks, arthropods, annelids, and cnidarians, representing one of the most striking examples of convergent evolution. Despite this convergence, regenerative capacity varies markedly among taxa: in vertebrates, regeneration is restricted, at best, to the lens or parts of the retina, as reported in some fish and amphibians, whereas certain gastropods and jellyfish can restore a complete eye even in the absence of residual lens or retinal tissue. A key structural distinction is that vertebrate camera eyes possess an inverted retina with a blind spot at the point of optic nerve penetration, a feature absent from most invertebrate eyes. Because of this structural divergence, it has remained unclear whether insights from invertebrate eye regeneration can be extrapolated to vertebrates. Here, we report regeneration of vertebrate-type camera eyes in *Peronia setoensis*, an air-breathing sea slug that uniquely possesses both cephalic eyes of typical molluscan architecture and extracephalic eyes of vertebrate-like structure distributed across the dorsal body surface. Surgical amputation experiments showed that the extracephalic eyes regenerated nearly completely, whereas the cephalic eyes did not. These findings identify *P. setoensis* as a promising model that bridges invertebrate and vertebrate eye regeneration research and as a system for investigating the regenerative hierarchy among organs within a single organism.

## Background

Eyes are adaptive traits that allow animals to sense their environment through light [1]. Among the various eye types, camera eyes (also called camera-type eyes or lens eyes) are structurally complex, comprising a single-chambered light-sensitive epithelium, a black pigment cell layer that shields the chamber from stray light, and a light-focusing lens [2]. Although the basic repertoire of photopigments is thought to have been established in the last common ancestor of bilaterians [3,4], the camera eye has evolved independently across multiple animal phyla, including vertebrates, mollusks, arthropods, annelids, and cnidarians [2].

Because animals with camera eyes are expected to rely heavily on vision, the ability to regenerate this organ following injury would confer a survival advantage. However, the regenerative capacity of vertebrate camera eyes is comparatively limited; at best, partial retinal regeneration and lens regeneration have been documented in some fish and amphibians (Figure 1A) [5-7]. Indeed, compensating for this limited regenerative capacity through artificial devices or stem cell-based transplantation is a central focus of ocular regenerative therapies in humans [8]. In contrast, complete camera eye regeneration occurs following surgical removal of the whole eye in certain gastropod mollusks and cnidarian medusae [9-11], and these invertebrates have attracted growing attention as model organisms for studying complete eye regeneration.

**Figure 1.**
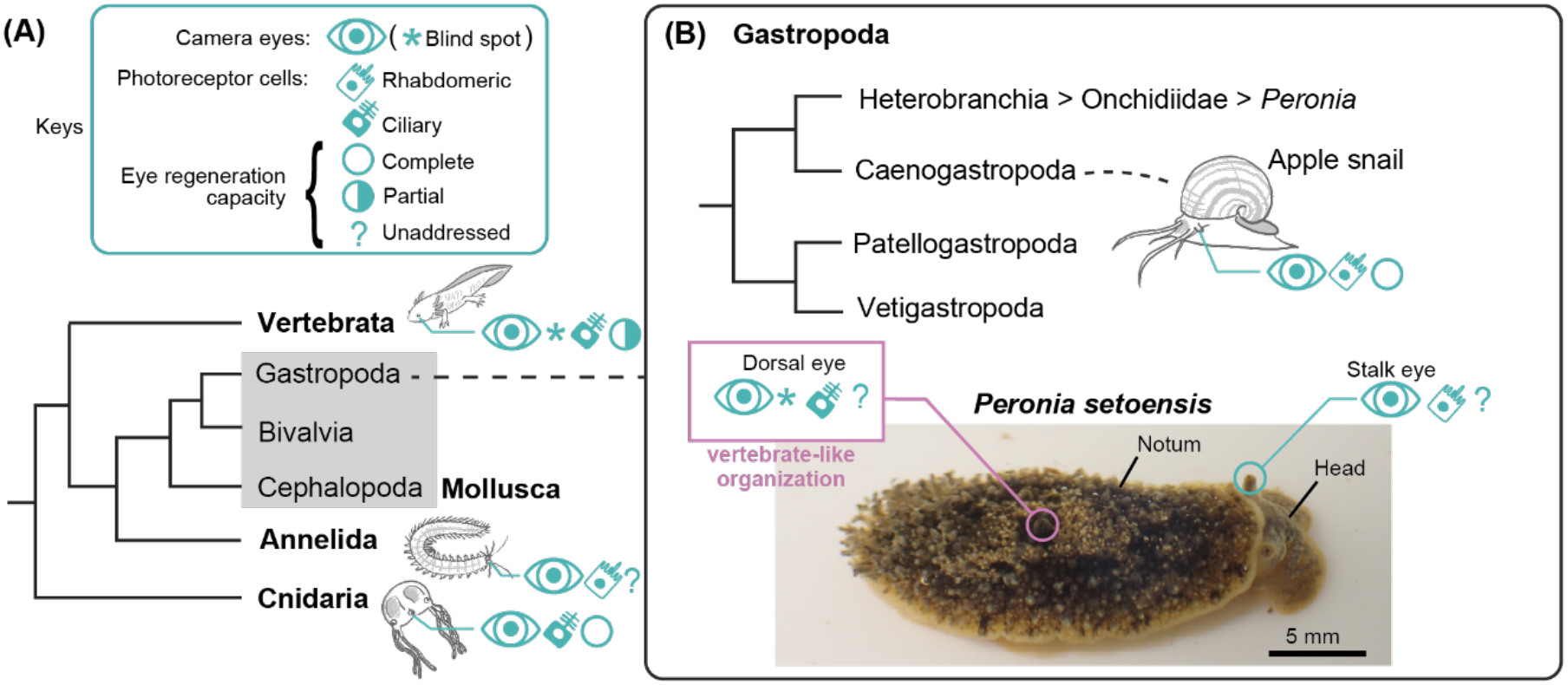
Phylogenetic position of *P. setoensis* and the evolution of camera eye composition and regenerative capacity across Metazoa. (A) A cladogram showing the phylogenetic position of Mollusca within Metazoa. (B) Phylogenetic position and external morphology of *P. setoensis*. Phylogenetic relationships are based on refs [18-20].

Two key structural differences must be considered when eye regeneration in mollusks and cnidarians is compared with that in vertebrates. One concerns the type of photoreceptor cells, and the other concerns the histological organization of the camera eye. Photoreceptor cells in extant animals are classified into two major types based on the subcellular compartment in which the photopigment is localized: rhabdomeric photoreceptor cells, in which the photopigment is localized to microvilli, and ciliary photoreceptor cells, in which it is localized to cilia [12,13]. In gastropod mollusks in which complete cephalic eye regeneration has been reported, the retina of the camera eye is predominantly composed of rhabdomeric photoreceptor cells [9,14,15]. This makes direct comparison with vertebrate eyes, whose photoreceptor cells are ciliary, difficult (Figure 1A, B). In contrast, the camera eyes suspended from the bell margin of box jellyfish medusae are composed of ciliary photoreceptor cells [16,17], suggesting greater cytological affinity with the vertebrate eye (Figure 1A).

The tissue architecture of a camera eye is determined by the orientation of the epithelial retinal sheet relative to the eye chamber and the associated arrangement of the optic nerve. Camera eyes in most metazoans, including all species in which complete regeneration has been documented, have an everted retina, in which the apical surface of the retinal epithelium bearing photopigments, whether microvillar or ciliary, faces the interior of the eye chamber [17,21,22]. In contrast, vertebrate camera eyes possess an inverted retina, in which the apical surface faces away from the chamber [21]. As a consequence, optic nerve fibers, which arise on the basal side of the retina facing the chamber, must pass through the retina to leave the eye, creating a region devoid of photoreceptor cells known as the “blind spot”. Thus, none of the invertebrates reported to date to be capable of complete camera eye regeneration possesses both the photoreceptor cell type and the tissue organization characteristic of the vertebrate camera eye (Figure 1A, B), which limits the applicability of insights from invertebrate eye regeneration to vertebrate systems. Therefore, identifying an invertebrate that possesses a “vertebrate-type” camera eye and high regenerative capacity remains a critical challenge for bridging regeneration research between invertebrate and vertebrate camera eyes.

While most gastropods possess only a single pair of cephalic eyes without a blind spot, most members of the subfamily Onchidiinae, including *Peronia setoensis*, possess a pair of molluscan-type cephalic eyes on the optic tentacles (hereafter, stalk eyes), as well as clusters of vertebrate-like extracephalic eyes with a blind spot on papillae protruding from the dorsal notum (hereafter, dorsal eyes) (Figure 1B) [23,24]. Furthermore, while the stalk eye retina is mainly composed of rhabdomeric photoreceptor cells, the dorsal eye retina is composed of ciliary photoreceptor cells, whose ultrastructure is characterized by lamellae formed by modified cilia [25-27]. In *Peronia verruculata*, these ciliary photoreceptor cells express Xenopsin2 [26], a member of an opsin family found in ciliary photoreceptor cells of other protostomes [3,28], together with the G protein α subunit Gα_o_ [29], and they hyperpolarize in response to light [25], as do the Go-mediated ciliary photoreceptor cells of the scallop distal retina [4,30]. To our knowledge, the dorsal eyes of Onchidiinae slugs therefore represent the only invertebrate camera eyes with a vertebrate-like tissue and cellular composition. An electrophysiological study in *P. verruculata* has shown that the dorsal eye retina is composed of off-responding photoreceptor cells [25], which are activated upon light attenuation rather than illumination, suggesting that dorsal eyes may detect approaching predators from the shadows they cast [31,32], analogous to the shading-response system reported in chitons [33].

Taking advantage of *P. setoensis*, which uniquely possesses both typical molluscan-type cephalic camera eyes and vertebrate-like extracephalic camera eyes (Figure 1B), we compared the regenerative capacities of these two eye types. Our amputation experiments revealed that dorsal (extracephalic) eyes underwent near-complete regeneration, whereas stalk (cephalic) eyes did not. To our knowledge, this is the first report of regeneration of an invertebrate camera eye that resembles the vertebrate eye in both cellular composition and tissue organization, and we propose *P. setoensis* as a new model for studying camera eye regeneration.

## Methods

### Collection and rearing of sea slugs

Juvenile *P. setoensis* were collected in October 2025 and in April and August 2026 from intertidal rocky shores near the Seto Marine Biological Laboratory, Kyoto University. Animals were collected by hand from rock surfaces in the intertidal zone during daytime low tides and transported to the laboratory. For rearing, juveniles were kept in 10-cm culture dishes (Iwaki, Cat.#: 1020-100) whose surfaces had been pre-colonized by benthic diatoms. Diatom cultures were established by incubating dishes in diatom culture medium composed of artificial seawater adjusted to 3–4% salinity (Iwaki, REI-SEA marine II) supplemented per liter with 100 µl KW21 (Daiichi), 5 g of a silicate supplement (Fuji Silysia Chemical, Gelculture), and 2 ml antibiotic-antimycotic solution (Nacalai Tesque, Cat.#: 09366-44). Up to five wild-caught juveniles were housed per dish. Dishes were filled to approximately half capacity with this medium and maintained at 25°C under a 14 h light/10 h dark photoperiod in a humidified incubator (MEE, CN-25C) at Okayama University. We replaced the medium and removed fecal matter by pipette daily. We transferred the animals to freshly colonized dishes weekly. Individuals were reared in the laboratory until their notum length reached 7 mm or more (corresponding to a notum area of approximately 30 mm^2^), and were then used for experiments. Although sexual maturity cannot be assessed from external morphology in this species, most field-collected individuals exceed 10 mm in notum length [34], suggesting that this size criterion selects for late-stage juveniles rather than adults.

### Eye amputation

For the experiments, we selected juveniles that had completed dorsal eye papilla (DEP) formation but had not yet reached adult size. Unlike adults, juveniles allow nutritional status to be assessed through body growth, enabling us to minimize the potential confounding influence of nutritional differences on DEP regeneration outcomes. Juveniles were anesthetized on ice in 7.5% MgCl_2_ in seawater (SW) for 30–60 min. The right or left optic tentacle was severed at approximately its midpoint, removing the stalk eye, and/or a single DEP located near the center of the notum (central DEP) was excised at its base using microscissors. The central DEP was chosen as the target because, despite variation in total DEP number among individuals, the DEP at this position is likely to form first and is therefore the most comparable across individuals [35]. After surgery, animals were allowed to recover in clean SW for approximately 10 min before being returned to their rearing conditions.

### Imaging

Photographs of live specimens were taken using a stereomicroscope (Olympus, SZX16) equipped with a digital camera (Canon, EOS Kiss X9). For fluorescence imaging, excised tissues were fixed in 4% paraformaldehyde (PFA) in filtered SW at 4°C overnight, transferred to 100% methanol, and stored at −30°C until use. For paraffin sectioning, tissues were fixed in Bouin’s fixative (a mixture of saturated picric acid, 37% formaldehyde, and acetic acid in a volume ratio of 15:5:1) at 4°C overnight, transferred to 70% ethanol, and stored at room temperature until use.

For confocal imaging, rehydrated samples were bleached in 5% hydrogen peroxide in phosphate-buffered saline under illumination overnight. Fluorescence staining was performed following the CUBIC-HV2 protocol [36] (CUBIC Stars, v. 2024-03; https://cubicstars.com/assets/docs/protocol.pdf), including delipidation, permeabilization, and immunostaining. Briefly, samples were treated with CUBIC-L (CUBIC Stars, Cat.#: CSCR001) at 37°C overnight, followed by incubation in CUBIC-HV2 Pre-wash Buffer (CUBIC Stars, Cat.#: CSCR003-1) at room temperature overnight. Samples were then pre-incubated in CUBIC-HV2 Staining Buffer (1× CUBIC-HV2 Staining Buffer [Cat.#: CSCR003-2] supplemented with 1× Additive B [Cat.#: CSCR003-4] and 1× Additive C [Cat.#: CSCR003-5], diluted in distilled water) for 2 h at room temperature, and subsequently incubated in the same buffer containing anti-acetylated tubulin antibody (Sigma-Aldrich, Cat.#: T6793; 1:500), Alexa Fluor 488-conjugated anti-mouse IgG2b recombinant VHH (PGI, Cat.#: SMS2BAF488-1-100; 1:500), rhodamine B isothiocyanate (RBITC; Sigma-Aldrich, Cat.#: 283924; 2.5 μg/ml), and 4’,6-diamidine-2-phenylindole dihydrochloride (DAPI; Roche, Cat.#: 10236276001; 5 μg/ml) for at least one week at room temperature in the dark. Stained samples were cleared using the SeeDB2G [37] protocol with graded iohexol solutions (Omnipaque 350; GE HealthCare), and imaged on a confocal laser scanning microscope (Evident, FV3000) with a 30× objective lens (Olympus, UPlanSApo 30XS). Three-dimensional image stacks were converted to TIFF format and manually segmented in 3D Slicer [38] (v. 5.8.1). Segmentation data were exported as STL files and rendered in Blender (v. 4.0).

For histological sectioning, samples were dehydrated in methyl benzoate followed by benzene, and embedded in paraffin (Leica, Cat.#: 39602004) melted at 65°C. Paraffin blocks were sectioned at 8 μm thickness using a microtome (Microm, HM325). Hematoxylin and eosin (H&E) staining was performed according to a standard protocol, and stained sections were mounted in EUKITT (ORS, Cat.#: 6.00.01.0001.06.01.EN). H&E sections were imaged using an APX100 benchtop microscope (Evident).

### Quantification of notum area and dorsal eye diameter

Dorsal-view images of live animals were used to measure body size and dorsal eye diameter. Outlines of the dorsal notum and dorsal eye were traced manually in Fiji/ImageJ (v. 1.54p) using the Freehand Selections tool and fitted to an ellipse (notum) or a circle (dorsal eye) using the Fit Ellipse and Fit Circle functions. The major axis of the fitted ellipse was recorded as notum length and its area as notum area; the diameter of the fitted circle was recorded as dorsal eye diameter.

### Experimental design

Sample sizes were not predetermined but were chosen to be comparable to those reported in previous publications [9,39]. Individuals that had reached a notum length of 7 mm or more were randomly selected for amputation experiments. Although blinding was not applied during the manual steps of 2D/3D segmentation, raw imaging data overlaid with segmentation ROIs have been deposited in figshare to ensure the transparency and reproducibility of our segmentation (see Availability of data and materials).

### Statistics

Statistical analyses were performed in Python (v. 3.10.11) using the SciPy library (v. 1.15.2) and NumPy (v. 2.2.6). Notum area, the number of DEPs, the number of dorsal eyes, and dorsal eye diameter were recorded before amputation and at 21 days post-amputation (dpa) in individually identified animals. Comparisons between the two time points were therefore paired within individuals, and only individuals measured at both time points were included. Because individual dorsal eyes could not be matched between 0 and 21 dpa, dorsal eye diameter was averaged across all dorsal eyes measured within the central DEP of each individual at each time point, and these individual means were used as the paired observations. Within each experiment, notum area and mean dorsal eye diameter were compared between 0 and 21 dpa using a two-sided paired *t*-test.

Regeneration was scored as a binary outcome (yes or no) for each individual. Dorsal eye regeneration was defined as the presence of at least one visible pigmented eyespot at the excision site by 21 dpa. Stalk eye regeneration was defined in the same way, as the presence of a visible pigmented eyespot at the distal end of the amputated tentacle. Differences in DEP regeneration rates between Experiments 1 and 3 were evaluated using a two-sided Fisher’s exact test, implemented with the fisher_exact function in SciPy, applied to a 2 × 2 contingency table because of the small sample sizes and low expected cell counts. Regeneration rates were calculated as the number of individuals exhibiting regeneration divided by the total number of individuals in each experiment. Ninety-five percent confidence intervals (95% CI) for the difference between regeneration rates were calculated using the Newcombe method. All tests were two-sided, and statistical significance was defined as *p* < 0.05.

## Results

The juveniles used in our amputation experiments had a mean notum length of 9.3 mm (*N* = 27), smaller than most of the specimens (10–23 mm) examined in ref [34], and bore 7–13 dorsal-eye-bearing papillae (DEP) (Table S1), overlapping the range of 8–12 reported for *P. setoensis* [34]. This suggests that, although the juveniles used in this study were immature with respect to body size, DEP formation was already complete by this stage. To compare the regenerative capacities of stalk eyes and DEP, we performed three independent surgical experiments: (Experiment 1) amputation of a single DEP near the center of the notum (central DEP), (Experiment 2) unilateral amputation of a stalk eye at the midpoint of the optic tentacle, and (Experiment 3) simultaneous amputation of both a central DEP and a stalk eye (Figure 2). Across all experimental conditions, the survival rate up to 21 days post-amputation (21 dpa) was 100% (27/27; Table S1). In Experiment 1, signs of dorsal eye regeneration, manifested as the appearance of black eye spots, were observed at approximately 14 dpa (Figure 2A, B). These spots did not necessarily appear simultaneously and increased in number as regeneration progressed. In six of the eight individuals, dorsal eyes regenerated at the site where the central DEP had been amputated (Figure 2B). In contrast, in Experiment 2, no stalk eye regenerated by 21 dpa in any individual (Figure 2C, D), unlike in some gastropod species reported to undergo complete cephalic eye regeneration [9,39]. To determine whether the difference in regenerative capacity observed between Experiments 1 and 2 reflected individual variation in regenerative capacity or differences intrinsic to the organs themselves, we performed central DEP amputation and unilateral stalk eye amputation simultaneously in the same individuals (Experiment 3; Figure 2E). At 21 dpa, 40% (4/10) of individuals exhibited dorsal eye regeneration, whereas none exhibited stalk eye regeneration (Figure 2F, G).

**Figure 2.**
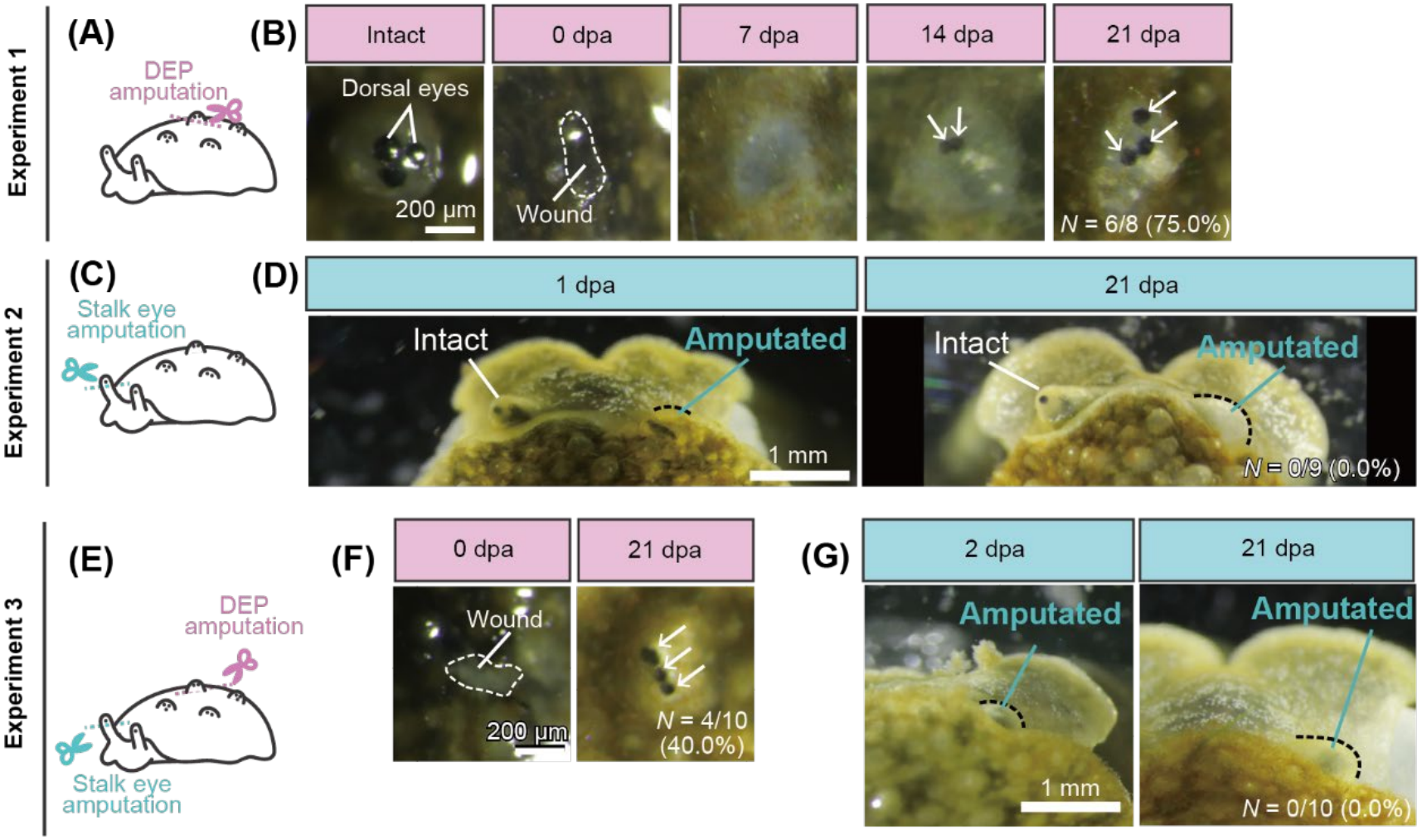
Regeneration of the dorsal and stalk eyes in *P. setoensis*. (A) A schematic illustrating the amputation site for DEP amputation. (B) The regeneration process of dorsal eyes in a representative individual. Arrows indicate the regenerating dorsal eyes. (C) A schematic illustrating the amputation sites for stalk eye amputation. (D) Left (intact) and right (amputated) stalk eyes at 1 dpa and 21 dpa in a representative individual. (E) A schematic illustrating the amputation sites in the simultaneous DEP and stalk eye amputation. (F, G) A regenerating DEP (F) and a non-regenerated stalk eye (G) in the simultaneous eye amputation. DEP, dorsal eye papilla; dpa, days post-amputation. Scale bars: 200 µm (B, F), 1 mm (D, G).

Mean notum area, used as a proxy for individual size, increased in all three experiments over the 21-day observation period (Figure 3A). This increase was statistically significant in Experiments 1 and 3 (*p* = 0.0043 and 0.0002, respectively) but did not reach statistical significance in Experiment 2 (*p* = 0.0527). Overall, these results suggest that the animals were generally not nutritionally deprived during this period. In Experiments 1 and 3, no new DEP formed at positions other than the amputation site in any individual over this period, irrespective of whether DEP regeneration occurred (Figure 3B). Although an intact DEP typically contained a dorsal eye cluster of two or three eyes, this number was not faithfully restored following regeneration, with both increases and decreases observed among individuals (Figure 3C). Individual dorsal eyes were smaller in regenerating DEPs at 21 dpa than in intact DEPs (Figure 3D).

**Figure 3.**
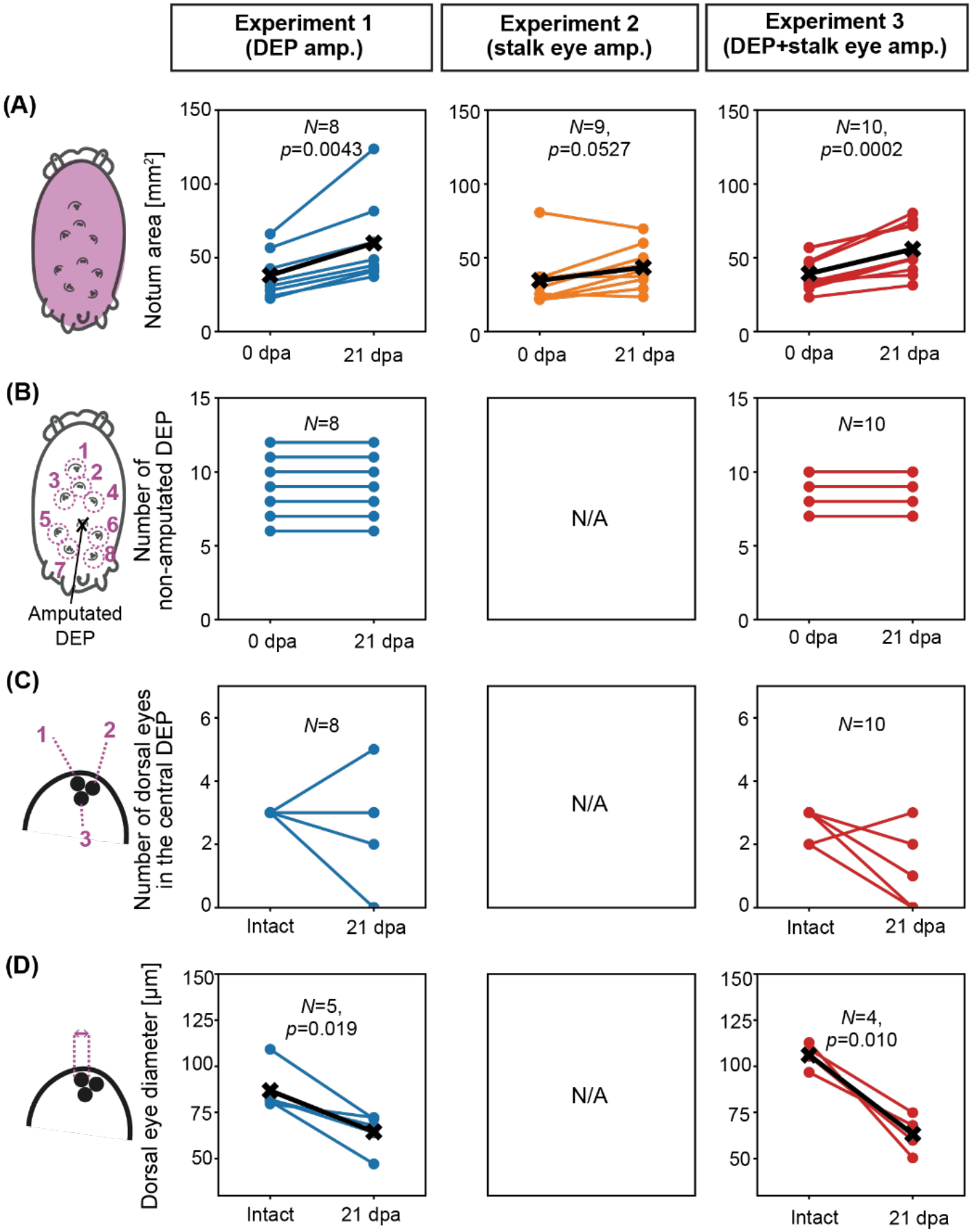
Quantitative characteristics before and after amputation. (A, B) Quantitative comparisons between 0 dpa and 21 dpa for notum area (A) and number of non-amputated DEPs (B). (C, D) Number of dorsal eyes (C) and dorsal eye diameter (D) in the intact and regenerating (21 dpa) central DEP. In (A, D), “×” denotes the mean value. dpa, days post-amputation; *N*, number of individuals; N/A, not applicable. Paired *t*-test (A, D).

To compare the structure of regenerating dorsal eyes with that of intact eyes, we harvested an intact DEP at the time of amputation and a regenerating DEP at 21 dpa from the same individual, and processed the tissues for histological sectioning and H&E staining. Intact dorsal eyes were characterized, from the outer to the inner side of the eye chamber, by a black pigment layer, a single layer of photoreceptor cells, and hypertrophic lens cells (Figure 4A). In contrast, although regenerating dorsal eyes showed clear recovery of the cup-shaped pigment layer, the identity of the cell aggregate within the cup could not be determined by H&E staining alone (asterisk in Figure 4B).

**Figure 4.**
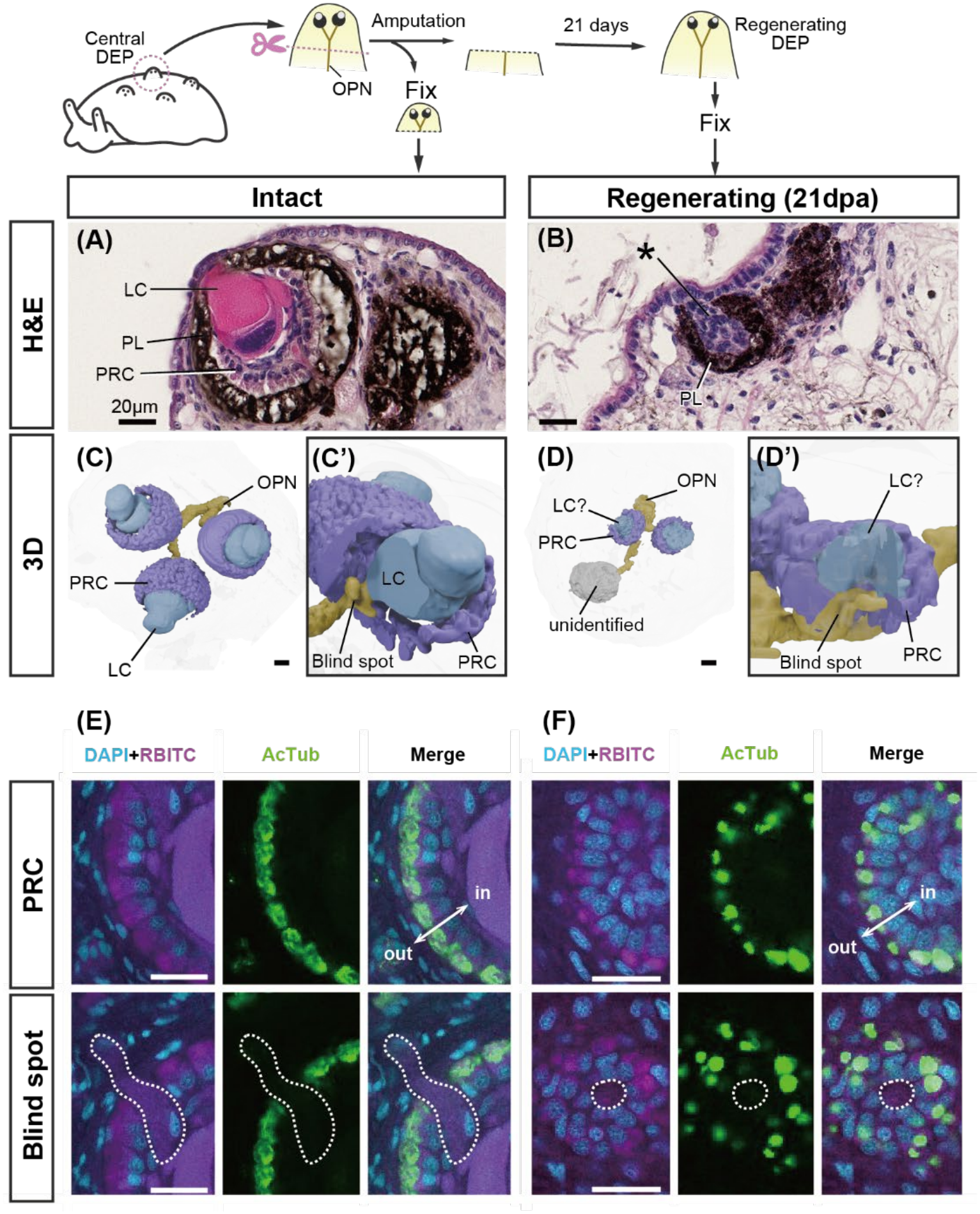
Histological comparison of intact and regenerating dorsal eyes. (A, B) H&E staining of the intact (A) and regenerating (B) DEP. The asterisk in (B) denotes a cell aggregate located within the cup-shaped pigment layer. (C, D) Dorsal view of 3D-reconstructed images of an amputated tissue fragment (C) and regenerating dorsal eye clusters (D), shown at the same scale. In the insets (C’, D’), the retina (purple) and lens (blue) are partially removed to expose the optic nerve (yellow) penetrating the retina. (E, F) Confocal sections showing the epithelial cell polarity of the retina (top) and the presence of the blind spot (bottom) in the intact (E) and regenerating (F) dorsal eyes. White dashed lines indicate the optic nerves penetrating the retina. AcTub, acetylated tubulin; dpa, days post-amputation; LC, lens cells; OPN, optic nerve; PL, pigment layer; PRC, photoreceptor cells; RBITC, rhodamine B isothiocyanate. Scale bars: 20 µm.

To observe tissue and cytological structure in greater detail, we next cleared fluorescently labeled samples and performed three-dimensional (3D) imaging by confocal laser scanning microscopy. 3D reconstruction based on tissue morphology visualized by RBITC staining showed that, within the excised DEP fragments, intact dorsal eyes were connected to a single optic nerve bundle via branching nerves, confirming successful removal of whole dorsal eyes except for the proximal optic nerve (Figure 4C). Both intact and regenerating dorsal eyes possessed a blind spot where the optic nerve penetrated the photoreceptor layer (Figure 4C’–D’). In addition, regenerating DEPs occasionally contained a cell aggregate lacking clear epithelial signatures. This cell aggregate was connected to the shared optic nerve of the regenerating dorsal eyes (Figure 4D). Labeling of microtubules with an anti-acetylated tubulin antibody showed that, in both intact and regenerating eyes, cilia of photoreceptor cells were oriented toward the outside of the eye chamber, consistent with an inverted retina (Figure 4E, F). The labeled cilia corresponded in position to the lamellar ciliary outer segments previously described by electron microscopy in *P. verruculata* dorsal eyes [25,27], and to the region where opsin immunoreactivity was previously detected [26]. The combination of nuclear staining, microtubule antibody staining, and RBITC-based visualization of cell outlines further confirmed the presence of a blind spot, formed by the optic nerve penetrating the retina, in both intact and regenerating dorsal eyes (Figure 4E, F). Taken together, although differentiation of lens cells after regeneration remained uncertain, our histological observations showed that regenerating dorsal eyes had restored some fundamental features of vertebrate-like camera eye structure, namely, a blind spot, an inverted retina, and an outermost pigment layer.

## Discussion

To investigate the regenerative capacity of eyes in *P. setoensis*, which possesses two structurally distinct types of camera eyes, we surgically amputated one or both types of eye. The regenerating dorsal eyes of *P. setoensis* possessed a black pigment layer, ciliary photoreceptor cells with inverted orientation, and a blind spot (Figure 4). Within the cup-shaped retina of regenerating dorsal eyes, we observed a densely packed cell aggregate lacking clear epithelial characteristics (Figure 4B, D); based on its spatial position, this mass may correspond to immature lens cells, but the lack of distinctive histological features (such as hypertrophic cells with strongly eosinophilic cytoplasm as seen in the intact dorsal eyes in Figure 4A) and of molecular markers prevented us from determining whether lens regeneration had occurred in this study. In addition to these relatively differentiated dorsal eyes, DEPs at 21 dpa occasionally contained cell masses lacking clear histological signatures that shared optic nerves with the differentiated eyes (Figure 4D). Given that dorsal eyes within a regenerating DEP do not form synchronously but instead appear to be added sequentially (Figure 2B), these histologically unidentified cell masses likely represent immature regenerating dorsal eyes. Although direct functional assessment awaits future study, these findings show that the dorsal eyes of *P. setoensis* are capable of regenerating the fundamental architecture of a vertebrate-like camera eye following complete removal. To our knowledge, *P. setoensis* is the only invertebrate in which near-complete regeneration of a vertebrate-like camera eye with an inverted retina and a blind spot has been documented (Figure 1). Elucidating the mechanisms underlying dorsal eye regeneration in *P. setoensis* may offer clues to how vertebrate camera eyes could acquire greater regenerative capacity.

Complete regeneration of cephalic eyes has been reported in certain gastropods, such as the apple snail *Pomacea canaliculata* [9] and the mud snail *Ilyanassa obsoleta* [11], in which pigmented eye primordia appear within 10 days of amputation. In contrast, the stalk eyes, which correspond to the cephalic eyes in *P. setoensis*, did not regenerate in any individual by 21 dpa (Figure 2D, G; Table S1). Since body size shrinkage would be an indicator of starvation in sea slugs [40], the maintenance or growth of notum size during the experimental period in juvenile *P. setoensis* (Figure 3A) indicates that the distinct regenerative outcomes of stalk and dorsal eyes in this animal reflect differences in organ-specific regenerative capacity rather than differences in nutritional status among individuals. This interpretation is further supported by Experiment 3, in which the stalk eye failed to regenerate even in individuals that regenerated the DEP (Figure 2F, G; Table S1). Thus, these results suggest that *P. setoensis* does not possess uniform regenerative capacity throughout the body, but rather that its regenerative capacity is hierarchically organized depending on organ type or anatomical location. Such intra-organismal differences in regenerative capacity have been documented in diverse animals; for example, the sacoglossan sea slug *Elysia* regenerates its entire body from the autotomized head but not the head from the body [41], and the axolotl regenerates its limbs and tail as an adult [42] but its lens only during a brief period after hatching [6]. In these cases, however, the body parts that differ in regenerative capacity also differ in function. In *P. setoensis*, by contrast, regenerative capacity differs between two types of camera eye that serve the same sensory modality, photoreception, but differ in photoreceptor cell type, tissue organization, and developmental timing. *P. setoensis* may therefore provide a case study for understanding how hierarchies of regenerative capacity evolve among organs of similar function within a single organism.

Why regenerative capacity is prioritized in dorsal eye clusters, of which there are numerous, over stalk eyes, of which there are only two, remains an open question. From a developmental perspective, this regeneration hierarchy may reflect differences in the underlying morphogenetic programs: whereas stalk eyes form once during embryonic development over a period of days, dorsal eyes are added sequentially over months during postembryonic development [35]. However, the juveniles used in our amputation experiments already showed signs that the normal addition of new dorsal eyes had ceased: no new DEPs formed during the 21-day observation window (Figure 3B). Collectively, these observations suggest that the regeneration we documented is not a direct continuation of normal development; rather, the morphogenetic program for dorsal eye formation remains latently accessible and can therefore be redeployed upon injury.

DEP regeneration was observed in 6 of 8 individuals in Experiment 1 (75.0%) and 4 of 10 individuals in Experiment 3 (40.0%) (Figure 2). The estimated difference in regeneration rates was 35.0 percentage points (95% CI: −9.6 to 64.3 percentage points), but the difference was not statistically significant (two-sided Fisher’s exact test, *p* = 0.188). The confidence interval of the difference in regeneration rate included zero, indicating substantial uncertainty consistent with the limited sample size. The lower DEP regeneration rate observed in Experiment 3 may reflect a trade-off in resource allocation caused by the concurrent healing of the amputated optic tentacle. However, obtaining a sample size sufficient to test this hypothesis solely by collecting juveniles from the wild was beyond the scope of this study, given both the low efficiency of this approach and its potential ecological impact. Notably, *P. setoensis* undergoes metamorphosis from the veliger larval stage before hatching and may therefore be relatively amenable to laboratory breeding compared with other species of the genus *Peronia* [35,43]. Establishing a laboratory colony of *P. setoensis* would provide an important experimental foundation for future investigations into the detailed process of dorsal eye regeneration, differences in regenerative capacity between dorsal eyes and stalk eyes, and whether simultaneous injuries at multiple sites affect healing and regeneration through competition for limited resources or other mechanisms.

We used juveniles in this study to allow monitoring of nutritional status throughout the experimental period. Whether the difference in regenerative capacity between cephalic and dorsal eyes observed here also holds in adult *P. setoensis* remains to be determined. A major obstacle to conducting equivalent experiments in adults is that indicators of sexual maturity and lifespan remain uncharacterized in *P. setoensis*, making it difficult to standardize conditions across individuals. In this respect, using juveniles that were clearly below adult size allowed us to monitor individual health status through the maintenance or growth of body size during the experimental period, thereby providing relatively reliable assurance that differences in outcomes reflected differences in experimental conditions rather than in individual health.

## Conclusions

*P. setoensis* provides the first invertebrate model in which camera eyes resembling those of vertebrates, with ciliary photoreceptor cells and an inverted retina, regenerate nearly completely. It thus complements apple snails, whose cephalic camera eyes differ from vertebrate eyes in both cell type and tissue organization but regenerate completely (Figure 1) [9,44]. These two gastropod species may illuminate the relationship between the histological and cytological diversity of camera eyes and their regenerative capacity, and ultimately offer insights into strategies for conferring regenerative competence on the vertebrate camera eye.

## Declarations

### Ethics approval

All experimental procedures were approved by the Animal Care and Use Committee of Okayama University (protocol#: OKU-2026651).

### Availability of data and materials

Raw image data will be made publicly available in figshare upon publication:

https://doi.org/10.6084/m9.figshare.32660532

### Authors’ contributions

Conceptualization, S.K.; investigation, S.K. and R.G.; funding acquisition, S.K.; writing – original draft, S.K.; writing – review and editing, all authors.

### Funding

This work was supported by the Japan Society for the Promotion of Science KAKENHI (Grant Nos.

25K18522 and 25KJ0149 to S.K.).

## Acknowledgements

We thank N. Katagiri and I. Mizukami for advice on the husbandry of *P. setoensis* and observation of dorsal eyes; staff at the Seto Marine Biological Laboratory, Kyoto University, for assistance with field sampling; staff at the Ushimado Marine Institute, Okayama University, for assistance with animal maintenance; and O. Hayasaka at Azumacho Station, Kagoshima University, for providing algae to feed *P. setoensis*. During the preparation of this manuscript, the authors used Claude (Opus 5.5, Anthropic) to improve the language and readability of the text. The authors reviewed and edited all content and take full responsibility for the publication.

